# Encoding the dimensions of severity: an autoencoder ensemble detects deviations from the normal state in laboratory mice

**DOI:** 10.64898/2026.12.04.771368

**Authors:** Steven R. Talbot, Sara Lutscher, Philipp L. S. Ohland, Lisa Goral, Julia D. Kschonek

## Abstract

Artificial intelligence is entering laboratory animal science, but severity assessment still relies mostly on daily values of a few variables. We tested whether an autoencoder, an unsupervised neural network, can express severity as the distance of an observation from the normal state. Thirty-one autoencoders compressed body weight change and four telemetry variables of 13 female C57BL/6J mice after transmitter implantation into a two-dimensional latent space. The anomaly score was the latent distance beyond the 95% prediction ellipse of the baseline (median over networks). The networks were applied unchanged to mice with dextran sulfate sodium colitis, colitis with restraint stress, and untreated controls (n = 8, 7, and 8). For mice withheld from training, the post-surgical course agreed with the Relative Severity Assessment score (RELSA, ρ = 0.91, 95% CI 0.87 to 0.96). The score separated both colitis groups from controls (AUC 0.88 and 0.86, both p = 0.007) and was 0 for all 70 post-baseline control observations. It compressed colitis severity relative to RELSA, and two mice near the 20% weight-loss endpoint stayed in the second of five levels. Principal component analysis and an input-space Mahalanobis distance performed similarly (AUC 0.77 to 0.93). Scaling each data set to its own range raised 84% of control scores above 0. An autoencoder latent space can express severity as a deviation from the normal state, but with five daily variables it showed no advantage over linear methods. Whether autoencoders add value for high-resolution home-cage monitoring data remains to be tested.

## Introduction

Directive 2010/63/EU requires that the actual severity of procedures is reported.^1^ Clinical scores, body weight thresholds and behavioral tests are the usual tools,^2–5^ but behavioral read-outs differ quantitatively between laboratories,^4^ and single measures capture only part of the multidimensional nature of severity.^5^ Composite measure schemes rank or select variables by principal component analysis (PCA) and cluster animals into severity classes.^6,7^ The Relative Severity Assessment score (RELSA) combines several variables into one value that is referenced to the maximum deviation observed in a reference model of known severity.^8,9^ Both approaches share the premise, stated explicitly by Morton,^10^ that the size of the deviation from a normal state reflects the degree of pain, suffering, or distress.

Machine learning is entering this field. Deep networks score facial expressions of pain and impaired well-being^11–13^ and track posture and movement,^14,15^ and automated home-cage monitoring records activity and physiology continuously at high resolution.^16,17^ Routine severity assessment, however, still relies mostly on daily values of a few variables, such as body weight, clinical scores, or telemetry means.^3,5,8^

In anomaly detection, a model learns the structure of normal data, and new observations are scored by how far they lie from it.^18,19^ Autoencoders are neural networks that compress input into a low-dimensional latent space and reconstruct it from there.^20,21^ Distances in the latent space or the reconstruction error then serve as anomaly scores.^22,23^ In animals, autoencoders have detected held-out behaviors as anomalies in home-cage videos of mice, ^24^ epileptogenesis in a rodent model from electroencephalography^25^ and anomalies in barn sensor data that preceded respiratory disease in pigs,^26^ and models of the healthy state have flagged anomalies in mouse telemetry.^27^ A non-linear network is not automatically better than a linear one. At its optimum, an autoencoder with linear activations spans the same subspace as PCA,^28,29^ and a benchmark across many data sets found no unsupervised anomaly detector that was generally superior.^30^

To our knowledge, no study has tested whether an autoencoder latent space can grade severity in laboratory animals from physiological data. We trained autoencoders on telemetry and body weight of mice after transmitter implantation and defined the anomaly score of an observation as its latent distance from the baseline state. We tested two hypotheses and one open question. (H1) The score follows the post-surgical course of severity. (H2) The score is higher in mice with colitis than in untreated controls, although the networks never saw colitis data. (H3, as an open question) Does the non-linear latent space capture severity in such data better than PCA or a distance computed directly from the input variables? Learned scores depend on analysis choices, so we also show how three such choices change the result.

## Animals, materials and methods

### Data

All data came from the public repository of the RELSA study.^8,31^ The source publication^8^ describes the experiments, which were approved by the Lower Saxony State Office for Consumer Protection and Food Safety (LAVES, license 15/1905) and followed the German animal protection law and Directive 2010/63/EU. No new animal experiments were performed for this study. The animals were female C57BL/6J mice from the Central Animal Facility of Hannover Medical School, 9 to 10 weeks old at transmitter implantation.

Five daily variables were available: body weight change (BWC, body weight in % of the baseline weight), heart rate (HR, beats per minute), heart rate variability (HRV, ms), core body temperature (Temp, °C) and home-cage activity (Act, counts). The training data came from 13 mice after intraperitoneal transmitter implantation (surgery group). Telemetry cannot be recorded before implantation. The baseline (day -1) therefore combines the pre-operative body weight with the telemetry of day 28, a late time point at which the mice had recovered from surgery. This mock baseline is the same as in the RELSA study.^8,31^ We trained on days -1, 0, 1, 3, 7, and 14 (78 observations). Days 2, 4, and 5 were scored but not used for training. The test data came from a later experiment in mice with implanted transmitters, which started after 28 days of post-operative recovery.^8^ Mice received 1% dextran sulfate sodium (DSS) in the drinking water for 5 days (colitis, n = 8), DSS combined with 60 min of daily restraint (colitis + stress, n = 7), or water only (controls, n = 8). The seven colitis + stress mice were seven of the 13 surgery mice, as their identifiers show, and the colitis and control mice were other animals. We used all complete observations from day -1 to day 13 (238 observations). Three colitis + stress mice have no data beyond day 5 or day 7 (Supplementary Table S1), consistent with the report that three mice in this group were euthanized at the humane endpoint of 20% weight loss.^8^

### Autoencoder ensemble

Each variable was min-max scaled with the minimum and maximum of the training observations, and these parameters were applied unchanged to all other data. The network had a dense layer with five units, a bottleneck with two units and a dense layer with five units, all with hyperbolic tangent activation, and a linear output layer with five units (87 trainable parameters, Figure 1A). It was trained to reproduce its input with the mean squared error loss, the Adam optimizer^32^ (learning rate 0.001), and mini-batches of 32 for 5,100 epochs. Two latent units were set by design for a planar baseline region. Hidden units, learning rate (the Adam default), and number of epochs were chosen heuristically and checked by leave-one-animal-out cross-validation in the surgery mice. At 5,100 epochs, the validation error was within 1% of its minimum (Supplementary Figure S1). A smaller network or learning rate raised it by a third or more, and a larger one changed it by less than 5% (Supplementary Table S2). Unlike anomaly detectors that are trained on normal data only,^18,19^ the networks were trained on baseline and post-surgical observations together, so the latent space spans the normal state and the deviations from it. Because a single network depends on its random initialization, ^33^ we trained 31 networks that differed only in the random seed and combined them as an ensemble, as proposed for supervised networks.^34^

**Figure 1.**
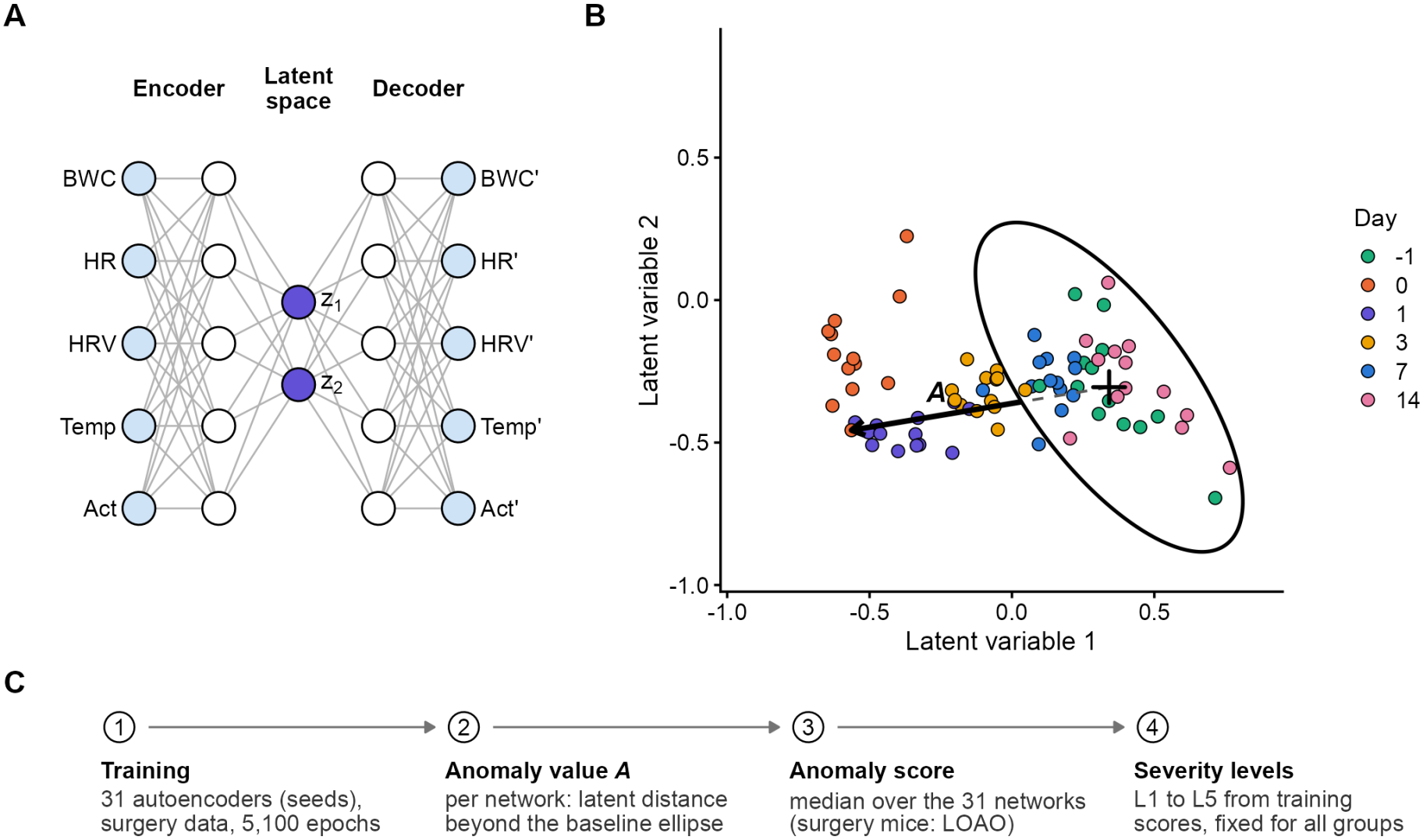
Autoencoder and anomaly score. **(A)** Network with five inputs, a two-unit latent space and five outputs. **(B)** Training observations in the latent space of one of the 31 networks, colored by day. Cross, baseline centroid. Ellipse, 95% prediction region of the baseline. The arrow marks the anomaly value A of one observation from the day of surgery. **(C)** Workflow. BWC, body weight change. HR, heart rate. HRV, heart rate variability. Temp, core body temperature. Act, activity. LOAO, leave one animal out.

### Anomaly score

For each network, the 13 baseline observations were projected into the latent space. Their mean *m* and covariance *S* defined the 95% prediction ellipse, the region expected to contain a new baseline observation with a probability of 95% under a bivariate normal distribution,^35^

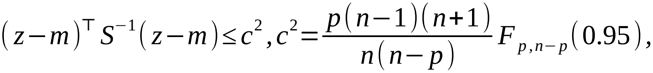

with *p*=2 latent dimensions, *n*=13 baseline observations, and *F_p, n_*_−*p*_(0.95), the 0.95 quantile of the F distribution. For an observation with latent coordinates *z*, *D* is its Euclidean and *M* its Mahalanobis distance from *m*. The ellipse boundary lies at the Mahalanobis distance *c*=3.06 from *m*, which is the fraction *c* / *M* of *D*. The anomaly value of one network is the part of *D* that lies beyond the ellipse,

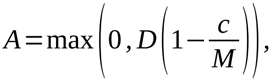

which is 0 inside the ellipse (Figure 1B). The anomaly score of an observation is the median of *A* over the 31 networks (Figure 1C). It is above 0 when most networks place the observation outside their baseline ellipse, which we call the outside-baseline region. Latent spaces of different networks are not aligned, so the anomaly value was computed per network.

Each surgery mouse was scored out of sample, that is, by networks trained without it: 31 networks were trained on the other 12 mice, with scaling and baseline ellipse estimated from those 12 mice (c = 3.13), and the held-out mouse was scored by their median. The test mice were scored by the 31 networks trained on all 13 surgery mice.

### Severity levels

The in-sample scores of the 78 training observations were grouped by optimal one-dimensional k-means with k = 4,^36^ chosen at the elbow of the within-cluster sum of squares (97% of the variance explained, Supplementary Table S3). Thresholds lie at the midpoints between adjacent cluster centers, and scores above the largest training score form level L5. All groups were assigned using these fixed thresholds. The levels are descriptive, data-driven bins and do not correspond to the legal severity categories.^1^

### Comparators

RELSA was computed with the RELSA package with the surgery study as reference. ^31^ RELSA uses the same five variables and, for the surgery group, the same animals. Convergent validation requires independent measurement procedures,^37^ so agreement between these two composites of the same inputs is only weak evidence of validity. As linear counterparts, we computed the anomaly value of a two-component PCA fitted to the scaled training data, with the identical ellipse construction, and the Mahalanobis distance to the training baseline in the five-dimensional input space. BWC is 100% at every baseline, so its baseline variance is zero, and we shrank the baseline covariance matrix toward a scaled identity^38^ (shrinkage intensity 0.52). The baseline region of this distance was the 95% prediction region in five dimensions. Both comparators were computed out of sample for the surgery mice, as for the autoencoder.

### Endpoints and statistics

The hypotheses, endpoints, number of epochs, ensemble and comparators were fixed in an analysis plan before the analyses reported here were run. The plan followed an exploratory analysis of the same data, which included the test groups, so the analysis is confirmatory in form only. H1 was assessed by Spearman’s ρ between the out-of-sample score and RELSA in the surgery mice, pooled over mice and days. RELSA is computed relative to the baseline, so day -1 was excluded, and the RELSA package returned no value for eight further observations (Supplementary Table S4). H2 used one value per mouse, the largest score on its available days from day 1 to day 9, the days with telemetry in all three test groups. ^39^ We computed the area under the receiver operating characteristic curve (AUC) for colitis versus control and colitis + stress versus control, with a two-sided exact permutation test. For H3, we computed the same measures for PCA, the Mahalanobis distance, and RELSA, and their paired differences to the autoencoder. Confidence intervals are percentile intervals from 2,000 bootstrap resamples of mice,^40^ drawn within groups for the AUC and identically for both scores of a paired difference. Secondary measures were the share of observations outside the baseline region and the agreement with RELSA in the colitis groups. The sample sizes were fixed by the source data. The study was not designed to show equivalence, and p-values were not adjusted for multiple comparisons. Because the colitis + stress mice had contributed to training, we repeated the scoring with 31 networks trained only on the six surgery mice that were not reused. Their AUCs and the check of hidden units and learning rate were added after the plan had been fixed.

We repeated the analysis with three alternative choices: scaling each data set to its own minimum and maximum, clustering severity levels separately within each group after this scaling, and using a single network instead of the ensemble.

All analyses were run in R 4.5.3^41^ with torch 0.17.0,^42,43^ Ckmeans.1d.dp 4.3.6, RELSA 0.0.1.9000, and ggplot2 4.0.3.^44^ Model reporting is adapted from the DOME recommendations, which were written for supervised learning^45^ (Supplementary Table S5).

## Results

### The score follows the post-surgical course (H1)

Scored by networks that had not seen them, all 13 mice lay outside the baseline region on the day of surgery (median score 0.59). The median fell to 0.37 on day 1, 0.21 on day 2, and 0.08 on day 3, rose to 0.15 on day 4, and was 0 from day 5 onward (Figure 2A). Four mice were still outside the baseline region on day 5 and one on day 14. Out of sample, 2 of 13 baseline observations lay outside the region, against a nominal rate of 5%. In-sample and out-of-sample scores agreed closely (Spearman ρ = 0.98, Supplementary Figure S2). The out-of-sample score agreed closely with RELSA (ρ = 0.91, 95% CI 0.87 to 0.96, Figure 2C).

**Figure 2.**
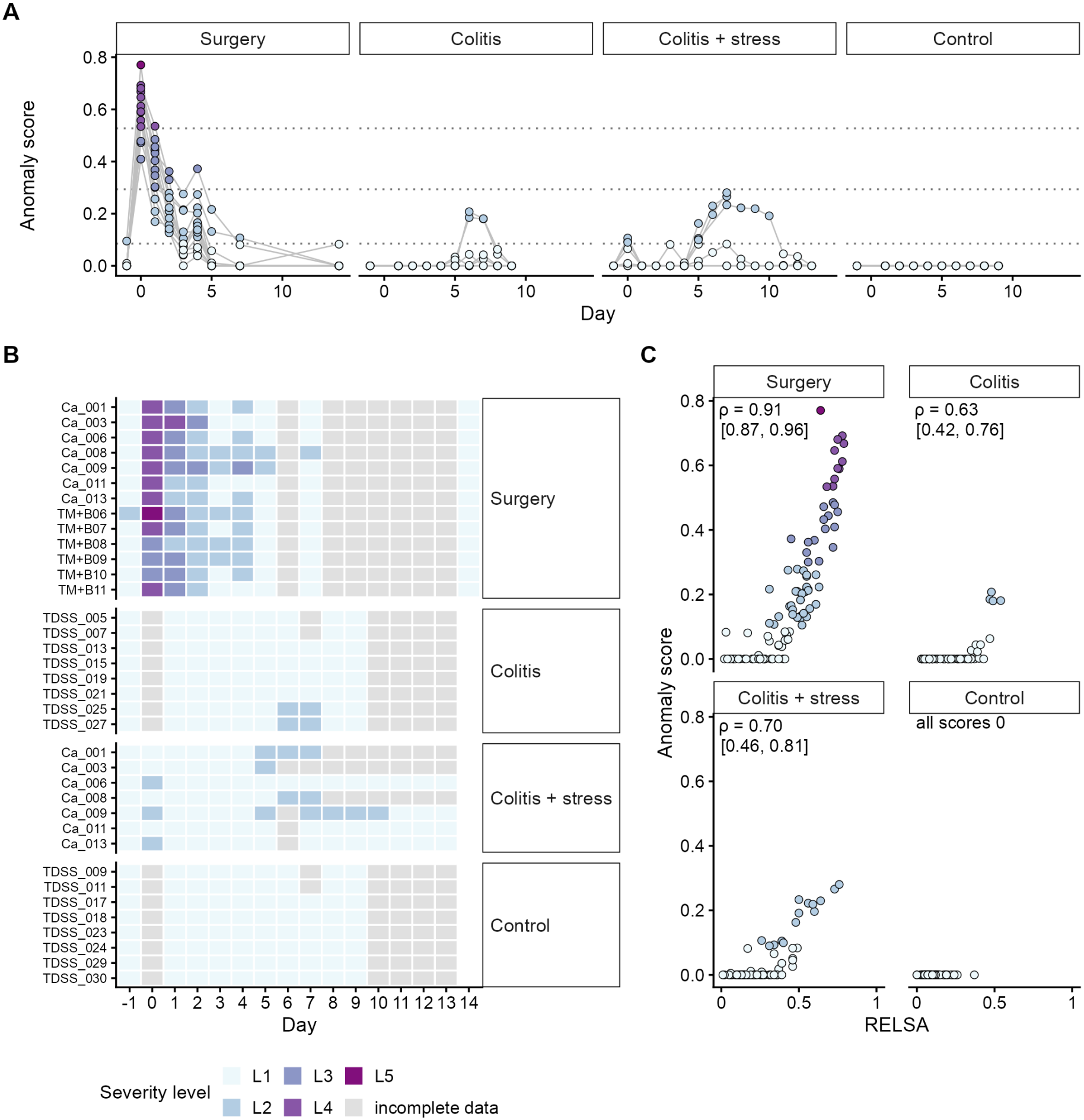
Severity course and agreement with RELSA. **(A)** Anomaly score over time. Gray lines connect the observations of each mouse, and colors show the severity level. Surgery mice are scored by networks that had not seen them. Dotted lines, level thresholds. **(B)** Severity level of every mouse on every day. Gray, incomplete data. **(C)** Anomaly score versus RELSA (day -1 excluded), with Spearman ρ and 95% animal-bootstrap CI.

The level thresholds were 0.09, 0.29, and 0.53, and the largest training score was 0.73. On the day of surgery, nine mice reached L4, three reached L3, and one mouse exceeded the training maximum when scored out of sample (L5, Figure 2B).

### The score separates colitis from control mice (H2)

In both colitis groups, the score rose from day 5 and peaked on days 6 and 7, later than after surgery and at a lower level (maximum 0.21 and 0.28 compared with 0.77, Figure 2A). After baseline, at least one observation lay outside the baseline region in 6 of 8 colitis mice and in all 7 colitis + stress mice, but none of the 70 control observations did. The score separated colitis from control mice (AUC = 0.88, 95% CI 0.75 to 1.00, p = 0.007) and colitis + stress from control mice (AUC = 0.86, 95% CI 0.71 to 1.00, p = 0.007). Because the largest score of every control mouse was 0, these AUCs reflect the share of mice with a score above 0 on days 1 to 9 (6 of 8 and 5 of 7). Mean scores after baseline ordered the groups as RELSA did (surgery 0.187, colitis + stress 0.040, colitis 0.015, control 0), with mean RELSA scores of 0.43, 0.27, 0.22, and 0.11. On day 0, for which only the colitis + stress group has telemetry, 5 of 7 mice already had small scores (up to 0.11, Supplementary Table S1).

The score agreed moderately with RELSA in the colitis group (ρ = 0.63, 95% CI 0.42 to 0.76) and in the colitis + stress group (ρ = 0.70, 95% CI 0.46 to 0.81, Figure 2C). Most observations in these groups had a score of 0 (57 of 70 and 48 of 75), so these correlations rest on few scores above 0. No colitis observation exceeded L2 (Figure 2B, Supplementary Figure S3). The two colitis + stress mice that reached 79.8% and 80.4% of their baseline weight on day 7 had scores of 0.28 and 0.27, just below the L3 threshold of 0.29, whereas RELSA scored them at 0.76 and 0.73, as high as the median RELSA on the day of surgery (0.73, Supplementary Figure S4). Networks trained without the colitis + stress mice gave similar results (ρ with RELSA in this group 0.68 versus 0.70, AUC 0.93 versus 0.86 for colitis + stress and 0.81 versus 0.88 for colitis) and placed no control observation outside the baseline region.

### Linear comparators performed similarly (H3)

In the surgery mice, PCA agreed with RELSA and the autoencoder (ρ = 0.91, 95% CI 0.86 to 0.95), and the Mahalanobis distance was slightly lower (ρ = 0.87, 95% CI 0.80 to 0.92), a difference of -0.05 (95% CI -0.10 to -0.002). In the colitis group, PCA agreed less with RELSA than the autoencoder (ρ = 0.36, 95% CI 0.08 to 0.67), and in the colitis + stress group more (ρ = 0.77, 95% CI 0.65 to 0.84). The Mahalanobis distance agreed about as well as the autoencoder, and the 95% intervals of all four paired differences included 0 (Figure 3A, Supplementary Table S4). For colitis versus control, the AUC was 0.77 for PCA and 0.81 for the Mahalanobis distance, and for colitis + stress versus control 0.91 and 0.93 (95% CIs in Figure 3B). The paired differences to the autoencoder ranged from -0.11 to 0.07. Their 95% intervals all reached or crossed 0 but were wide (limits from -0.28 to 0.21, Supplementary Table S4), so differences of this size in either direction cannot be excluded. RELSA had the highest AUCs (0.93, 95% CI 0.77 to 1.00, and 0.98, 95% CI 0.89 to 1.00), with differences to the autoencoder of 0.05 (95% CI -0.05 to 0.19) and 0.12 (95% CI 0.00 to 0.29). PCA placed 2 of 70 control observations outside its baseline region, and the Mahalanobis distance none.

**Figure 3.**
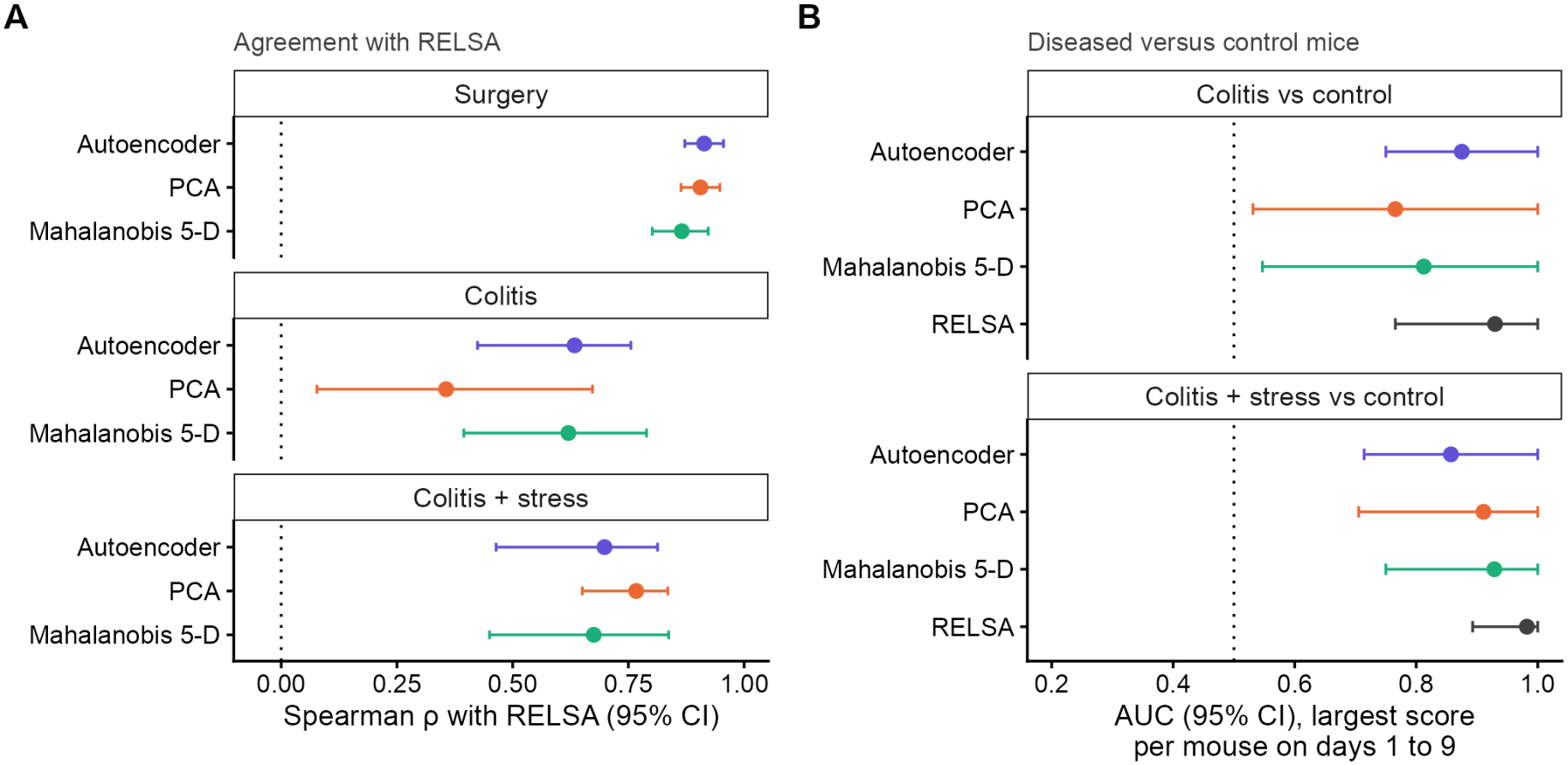
Autoencoder versus linear comparators. **(A)** Spearman correlation with RELSA (95% animal-bootstrap CI). **(B)** Area under the curve for colitis and colitis + stress versus control mice, based on the largest score of each mouse on days 1 to 9 (95% bootstrap CI). Dotted lines, no association and chance level.

### Three choices that change the result

With each data set scaled to its own range, 84% of control observations lay outside the baseline region, with scores up to 0.64 (largest training score 0.73, Figure 4A). Clustering severity levels within each group after own-range scaling produced a top level in every group, so that 19% of the control observations fell into the highest level (Figure 4B). Single networks reached AUCs between 0.73 and 0.88 for colitis and between 0.82 and 0.98 for colitis + stress. Fifteen of the 31 networks placed control observations outside the baseline region, up to 16% of them in one network (Figure 4C).

**Figure 4.**
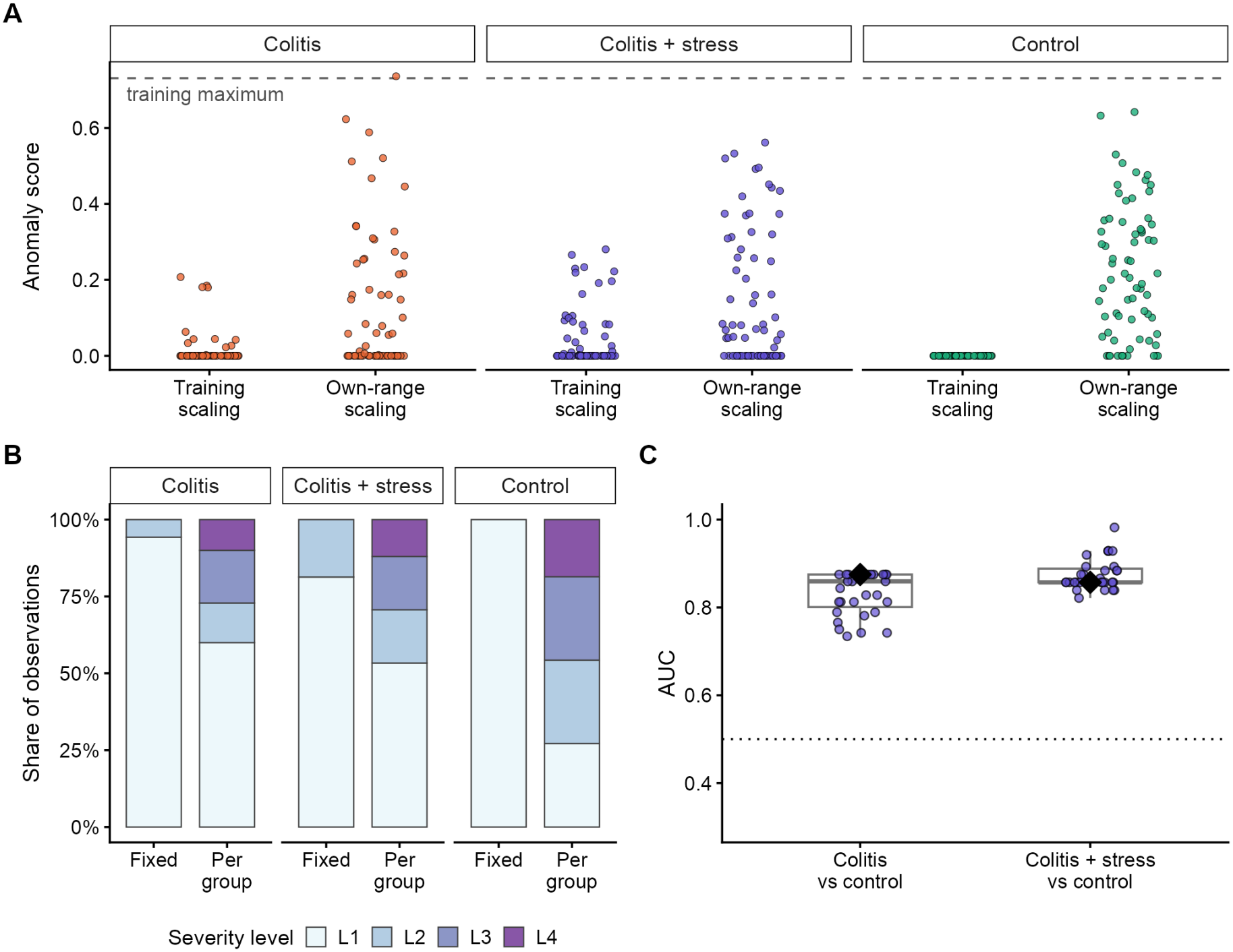
Three analysis choices that change a learned severity score. **(A)** Scores of the test groups with scaling parameters from the training data and with each data set scaled to its own range. Dashed line, largest training score. **(B)** Severity levels from the fixed training thresholds and from own-range scaling followed by k-means within each group. **(C)** AUC of the 31 single networks (dots) and of their ensemble median (diamond). Boxes, median and interquartile range of the single networks. Dotted line, chance level.

## Discussion

An ensemble of autoencoders trained on 13 mice after surgery expressed severity as a distance from the normal state. Without severity labels, the score reproduced the post-surgical course out of sample, separated mice with colitis from untreated controls and did not flag a single control observation. The only label it required was which observations were baseline. It did not capture severity better than PCA with the same construction or than a Mahalanobis distance in the input space, and RELSA had the highest point estimates. With 7 or 8 mice per group, these comparisons cannot establish equivalence, and moderate differences in either direction remain possible.

That linear methods performed as well is plausible for these data. Five daily means are a low-dimensional input, and with two latent dimensions there may be little curved structure for a non-linear network to exploit. The autoencoder also learned the structure of one procedure. In the surgery data, severity appears as tachycardia, reduced HRV, reduced activity, and weight loss. Colitis produced weight loss with smaller changes in heart rate and HRV (Supplementary Figure S5). Such a pattern is projected onto a latent space learned from surgery, which likely explains the compressed scores. In the two mice near the humane endpoint, the weight loss of about 20% exceeded the largest loss in the training data (15.5%), and their scores stayed in L2, while RELSA, which weights each variable separately, rated them like mice on the day of surgery. Body weight relates to other signs of distress in a model-dependent way,^3,46^ and a latent space inherits the weighting of its training data.

For daily data of a few variables like ours, established multivariate methods such as PCA, a Mahalanobis distance, or RELSA were sufficient, and the neural network added complexity without a measurable gain. This needs confirmation in other models but argues for a linear baseline whenever a learned severity score is proposed. Automated home-cage monitoring records activity, temperature, and other signals continuously, at minute or second resolution and across circadian cycles.^16,17,47^ In a retrospective study at three institutions, machine learning alerts based on home-cage locomotion identified mice in distress 3 to 6 days before clinical signs or death were noticed.^48^ We expect, but have not tested, that non-linear compression is more useful for data of this size and structure, because severity may change the shape of daily activity and physiology profiles and not only a few daily means.

The ensemble made the score more specific. Single networks with identical architecture and data differed in their sensitivity to colitis, and 15 of the 31 placed control observations outside the baseline region. The median over 31 networks kept only deviations that most networks agreed on, and no control observation remained outside. We introduced the ensemble after the exploratory analysis had shown this seed dependence, so the gain should be confirmed in new data. Reporting a single network gives an incomplete picture of a learned score.^33,49^

The anomaly score and RELSA start from different references. The anomaly score needs only a description of the normal state and a training set that contains deviations from it. This would be an advantage where no reference model of known severity exists. The price is that the score represents only deviations of the kind and size that the training data contained, and that it has no direction. A higher HRV or a lower heart rate than baseline counts the same way as signs of distress, whereas RELSA assigns each variable a direction that counts as severity.

The first two choices in Figure 4 are generic risks for learned severity scores. Preprocessing steps such as scaling are fitted quantities and must be estimated on the training data only. ^50,51^ Scaling the test sets to their own range removed the absolute size of the deviation and made untreated controls look nearly as abnormal as mice after surgery. Thresholds clustered within each group always produce a top level, even in a group without intervention, and must therefore be fixed on the training data and transferred unchanged.

The study has clear limits. The training set comprised 13 female mice of one strain, one procedure, and one facility, and the test groups had 7 or 8 mice. All confidence intervals are therefore wide, and percentile bootstrap intervals with so few mice tend to be too narrow. The correlations with RELSA pool observations over mice and days and mainly reflect the common time course, not differences between mice on the same day. The baseline ellipse assumes a bivariate normal distribution of 13 latent points. Deeper networks or larger latent spaces were not examined. Three colitis + stress mice have no data after day 5 or day 7, so their largest scores may be underestimated. The mock baseline describes recovered mice carrying a transmitter, the appropriate reference for the test groups, which had all carried their transmitters for at least 28 days. The only cohort from another facility, male C57BL/6N mice with sepsis and a different transmitter position, could not serve as an external test, because body weight was missing during the acute phase and its baseline already differed from the training baseline (heart rate 592 versus 454 beats per minute, temperature 34.8 versus 36.6 °C). A transfer to another facility, strain, or sex would therefore need its own baseline.

In summary, an autoencoder latent space can express severity as a deviation from the normal state, but with five daily variables it showed no advantage over linear methods. Without severity labels, it reproduced the post-surgical course and separated colitis from untreated controls when scaling and thresholds came from the training data and an ensemble of networks was used. Its grading did not carry over from surgery to colitis. High-resolution data from automated home-cage monitoring are the setting in which we expect autoencoders to add value, and testing this is the aim of a follow-up study.

## Acknowledgements

We thank all FOR2591 scientists who shared their data.

The authors declare that generative AI (GenAI) was used in the creation of this manuscript. GenAI assisted with code review and text editing. No figure or image content was generated by AI. The authors made all scientific decisions, verified all code, results, and text, and take full responsibility for the content.

## Author contributions

SRT: conceptualization, methodology, software, formal analysis, data curation, visualization, funding acquisition, writing (original draft, review and editing). SL: data curation, validation, writing (review and editing). PLSO: data curation, validation, writing (review and editing). LG: writing (review and editing). JDK: conceptualization, data curation, validation, writing (review and editing). All authors approved the final version.

## Statements and declarations

### Ethical considerations

Ethical approval was not required for this study because it re-analyzed published data and no new animal experiments were conducted. The original experiments were approved by the Local Institutional Animal Care and Research Advisory Committee and permitted by the Lower Saxony State Office for Consumer Protection and Food Safety (LAVES, Oldenburg, Germany, license 15/1905).

### Declaration of conflicting interest

The authors declared no potential conflicts of interest with respect to the research, authorship, and/or publication of this article.

### Funding statement

This work was funded by the German Research Foundation (Deutsche Forschungsgemeinschaft, DFG), research unit FOR2591 (TA 2072/1-1).

### Data availability

Publicly available data were analyzed in this study. The raw data are available at https://github.com/mytalbot/RELSA/tree/master/raw_data. The analysis code, the analysis plan, and the derived data are available from the corresponding author on request.

## Supplemental material

The Supplementary Material contains Supplementary Figures S1 to S5 and Supplementary Tables S1 to S5.

## Notes

### Competing Interest Statement

The authors have declared no competing interest.

## References

1. European Parliament and Council of the European Union. Directive 2010/63/EU on the protection of animals used for scientific purposes. Off J Eur Union 2010; L 276: 33–79.

2. Langford DJ, Bailey AL, Chanda ML, et al. Coding of facial expressions of pain in the laboratory mouse. Nat Methods 2010; 7: 447–449.

3. Talbot SR, Biernot S, Bleich A, et al. Defining body-weight reduction as a humane endpoint: a critical appraisal. Lab Anim 2020; 54: 99–110.

4. Jirkof P, Abdelrahman A, Bleich A, et al. A safe bet? Inter-laboratory variability in behaviour-based severity assessment. Lab Anim 2020; 54: 73–82.

5. Keubler LM, Hoppe N, Potschka H, et al. Where are we heading? Challenges in evidence-based severity assessment. Lab Anim 2020; 54: 50–62.

6. van Dijk RM, Koska I, Bleich A, et al. Design of composite measure schemes for comparative severity assessment in animal-based neuroscience research: A case study focussed on rat epilepsy models. PLoS One 2020; 15: e0230141.

7. Reiber M, von Schumann L, Buchecker V, et al. Evidence-based comparative severity assessment in young and adult mice. PLoS One 2023; 18: e0285429.

8. Talbot SR, Struve B, Wassermann L, et al. RELSA—A multidimensional procedure for the comparative assessment of well-being and the quantitative determination of severity in experimental procedures. Front Vet Sci 2022; 9: 937711.

9. Mallien AS, Pfeiffer N, Brandwein C, et al. Comparative Severity Assessment of Genetic, Stress-Based, and Pharmacological Mouse Models of Depression. Front Behav Neurosci 2022; 16: 908366.

10. Morton DB. A Model Framework for the Estimation of Animal ‘Suffering’: Its Use in Predicting and Retrospectively Assessing the Impact of Experiments on Animals. Animals (Basel) 2023; 13: 800.

11. Tuttle AH, Molinaro MJ, Jethwa JF, et al. A deep neural network to assess spontaneous pain from mouse facial expressions. Mol Pain 2018; 14: 1744806918763658.

12. Andresen N, Wöllhaf M, Hohlbaum K, et al. Towards a fully automated surveillance of well-being status in laboratory mice using deep learning: Starting with facial expression analysis. PLoS One 2020; 15: e0228059.

13. McCoy ES, Park SK, Patel RP, et al. Development of PainFace software to simplify, standardize, and scale up mouse grimace analyses. Pain 2024; 165: 1793–1805.

14. Mathis A, Mamidanna P, Cury KM, et al. DeepLabCut: markerless pose estimation of user-defined body parts with deep learning. Nat Neurosci 2018; 21: 1281–1289.

15. Pereira TD, Tabris N, Matsliah A, et al. SLEAP: A deep learning system for multi-animal pose tracking. Nat Methods 2022; 19: 486–495.

16. Kahnau P, Mieske P, Wilzopolski J, et al. A systematic review of the development and application of home cage monitoring in laboratory mice and rats. BMC Biol 2023; 21: 256.

17. Grieco F, Bernstein BJ, Biemans B, et al. Measuring Behavior in the Home Cage: Study Design, Applications, Challenges, and Perspectives. Front Behav Neurosci 2021; 15: 735387.

18. Chandola V, Banerjee A, Kumar V. Anomaly detection: A survey. ACM Comput Surv 2009; 41: 1–58.

19. Ruff L, Kauffmann JR, Vandermeulen RA, et al. A Unifying Review of Deep and Shallow Anomaly Detection. Proc IEEE 2021; 109: 756–795.

20. Kramer MA. Nonlinear principal component analysis using autoassociative neural networks. AIChE J 1991; 37: 233–243.

21. Hinton GE, Salakhutdinov RR. Reducing the dimensionality of data with neural networks. Science 2006; 313: 504–507.

22. Sakurada M, Yairi T. Anomaly detection using autoencoders with nonlinear dimensionality reduction. In: Proceedings of the MLSDA 2014 2nd workshop on machine learning for sensory data analysis. New York, NY: ACM, 2014, pp. 4–11.

23. Pang G, Shen C, Cao L, et al. Deep Learning for Anomaly Detection: A Review. ACM Comput Surv 2021; 54: 1–38.

24. Nwokedi EI, Bains RS, Bidaut L, et al. Unsupervised detection of mouse behavioural anomalies using two-stream convolutional autoencoders. arXiv preprint, 2021. DOI: 10.48550/arXiv.2106.00598.

25. Farahat A, Lu D, Bauer S, et al. Diagnosing epileptogenesis with deep anomaly detection. In: Proceedings of the 7th machine learning for healthcare conference. PMLR 182, 2022, pp. 325–342.

26. Cowton J, Kyriazakis I, Plötz T, et al. A Combined Deep Learning GRU-Autoencoder for the Early Detection of Respiratory Disease in Pigs Using Multiple Environmental Sensors. Sensors (Basel) 2018; 18: 2521.

27. Aminian M, Andrews-Polymenis H, Gupta J, et al. Mathematical methods for visualization and anomaly detection in telemetry datasets. Interface Focus 2020; 10: 20190086.

28. Bourlard H, Kamp Y. Auto-association by multilayer perceptrons and singular value decomposition. Biol Cybern 1988; 59: 291–294.

29. Baldi P, Hornik K. Neural networks and principal component analysis: Learning from examples without local minima. Neural Netw 1989; 2: 53–58.

30. Han S, Hu X, Huang H, et al. ADBench: Anomaly Detection Benchmark. In: Advances in neural information processing systems 35. 2022, pp. 32142–32159.

31. Talbot SR. RELSA: Relative severity assessment score. R package version 0.0.1.9000 with raw data (folder raw_data, commit e68e845). GitHub, 2022, https://github.com/mytalbot/RELSA (accessed 2 December 2026).

32. Kingma DP, Ba J. Adam: A method for stochastic optimization. In: 3rd international conference on learning representations (ICLR 2015). San Diego, CA, 2015. DOI: 10.48550/arXiv.1412.6980.

33. Bouthillier X, Delaunay P, Bronzi M, et al. Accounting for variance in machine learning benchmarks. In: Proceedings of machine learning and systems. 2021, pp. 747–769.

34. Lakshminarayanan B, Pritzel A, Blundell C. Simple and scalable predictive uncertainty estimation using deep ensembles. In: Advances in neural information processing systems 30. 2017, pp. 6402–6413.

35. Chew V. Confidence, prediction, and tolerance regions for the multivariate normal distribution. J Am Stat Assoc 1966; 61: 605–617.

36. Wang H, Song M. Ckmeans.1d.dp: Optimal k-means clustering in one dimension by dynamic programming. R J 2011; 3: 29–33.

37. Campbell DT, Fiske DW. Convergent and discriminant validation by the multitrait-multimethod matrix. Psychol Bull 1959; 56: 81–105.

38. Ledoit O, Wolf M. A well-conditioned estimator for large-dimensional covariance matrices. J Multivar Anal 2004; 88: 365–411.

39. Matthews JNS, Altman DG, Campbell MJ, et al. Analysis of serial measurements in medical research. BMJ 1990; 300: 230–235.

40. Field CA, Welsh AH. Bootstrapping clustered data. J R Stat Soc Series B Stat Methodol 2007; 69: 369–390.

41. R Core Team. R: A language and environment for statistical computing. Vienna: R Foundation for Statistical Computing, 2026, https://www.R-project.org/ (accessed 2 December 2026).

42. Falbel D, Luraschi J. *torch: Tensors and neural networks with ’GPU’ acceleration*. R package version 0.17.0, 2026. DOI: 10.32614/CRAN.package.torch.

43. Paszke A, Gross S, Massa F, et al. PyTorch: An imperative style, high-performance deep learning library. In: Advances in neural information processing systems 32. Red Hook, NY: Curran Associates, 2019, https://proceedings.neurips.cc/paper/2019/hash/bdbca288fee7f92f2bfa9f7012727740-Abstract.html (accessed 2 December 2026).

44. Wickham H. ggplot2: Elegant graphics for data analysis. Cham: Springer, 2016.

45. Walsh I, Fishman D, Garcia-Gasulla D, et al. DOME: Recommendations for supervised machine learning validation in biology. Nat Methods 2021; 18: 1122–1127.

46. Brochut M, Heinonen T, Snäkä T, et al. Using weight loss to predict outcome and define a humane endpoint in preclinical sepsis studies. Sci Rep 2024; 14: 21150.

47. Talbot SR, Tolba RH, Bleich A. Beyond single metrics: Multi-parameter home-cage monitoring improves welfare assessment. Lab Anim 2026; 60: 20–24.

48. Eswaraka J, Gommet C, Diomaiuta D, et al. Enhanced health evaluation in mice using continuous home-cage monitoring and machine learning: a multicentric study. Lab Anim (NY) 2026; 55: 275–281.

49. Pineau J, Vincent-Lamarre P, Sinha K, et al. Improving reproducibility in machine learning research (a report from the NeurIPS 2019 reproducibility program). J Mach Learn Res 2021; 22: 1–20.

50. Kapoor S, Narayanan A. Leakage and the reproducibility crisis in machine-learning-based science. Patterns (N Y) 2023; 4: 100804.

51. Lones MA. Avoiding common machine learning pitfalls. Patterns (N Y) 2024; 5: 101046.

