## Supplementary Material for "Encoding the dimensions of severity: an autoencoder ensemble detects deviations from the normal state in laboratory mice"

Correspondence: Steven R. Talbot, stalbot@ukaachen.de


#### Contents



| | |
|---|---|
| Supplementary Figure S1 | Number of training epochs |
| Supplementary Figure S2 | In-sample versus out-of-sample anomaly scores |
| Supplementary Figure S3 | All groups in the latent space of one network |
| Supplementary Figure S4 | Body weight change versus anomaly score |
| Supplementary Figure S5 | Raw variables over time |
| Supplementary Table S1 | Descriptive statistics per group and day |
| Supplementary Table S2 | Cross-validation check of the network settings |
| Supplementary Table S3 | Severity levels |
| Supplementary Table S4 | All endpoints for the autoencoder, the linear comparators and RELSA |
| Supplementary Table S5 | Model reporting adapted from the DOME recommendations |

### Supplementary Figures

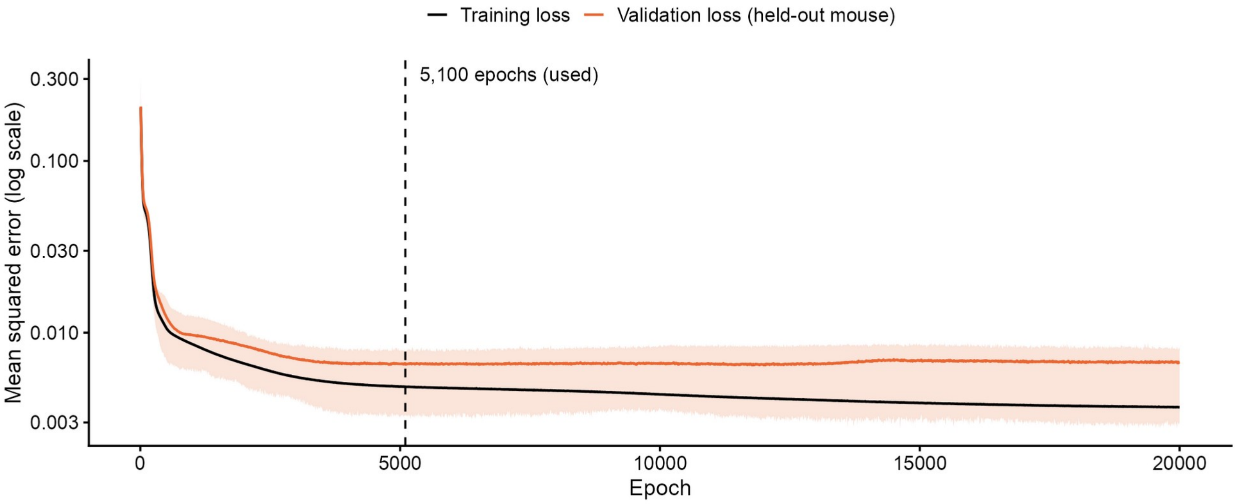


**Supplementary Figure S1.** Number of training epochs. Mean training loss and mean validation loss of the held-out mouse in leave-one-animal-out cross-validation (13 folds, 3 seeds), with the interquartile range of the validation loss as band. Dashed line, the 5,100 epochs used for all networks. The smoothed validation loss was 0.00658 at 5,100 epochs and had its minimum of 0.00652 at 11,950 epochs.

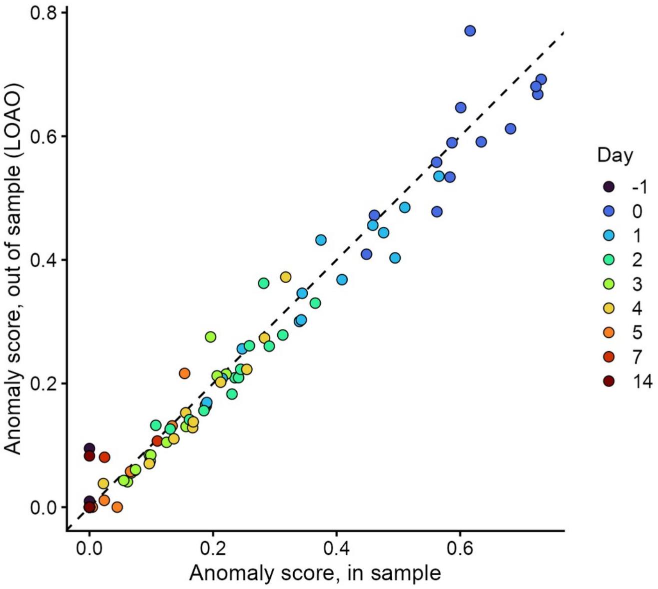


**Supplementary Figure S2.** In-sample versus out-of-sample anomaly scores of the 13 surgery mice. Out-of-sample scores come from 31 networks trained without the mouse. Dashed line, identity.

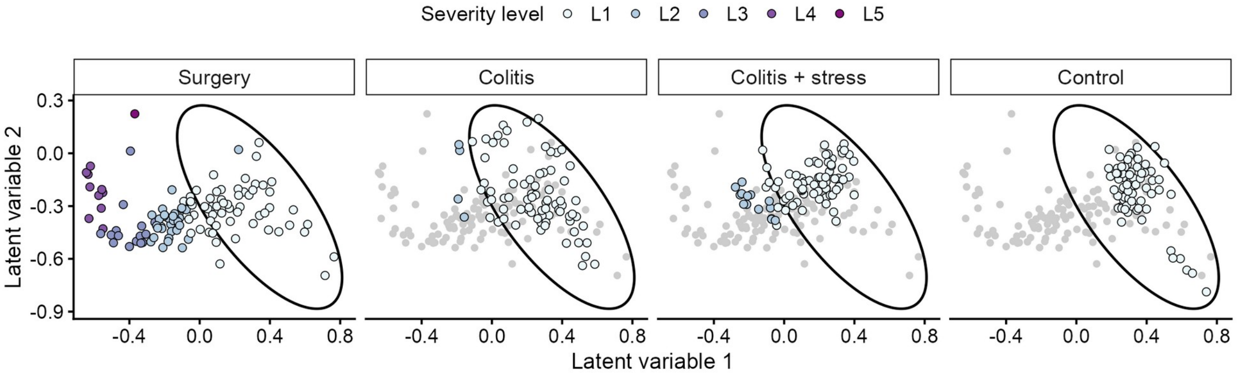


**Supplementary Figure S3.** All groups projected into the latent space of one of the 31 networks. Gray points, surgery observations. Ellipse, 95% prediction region of the baseline. Colors show the severity level of the ensemble score.

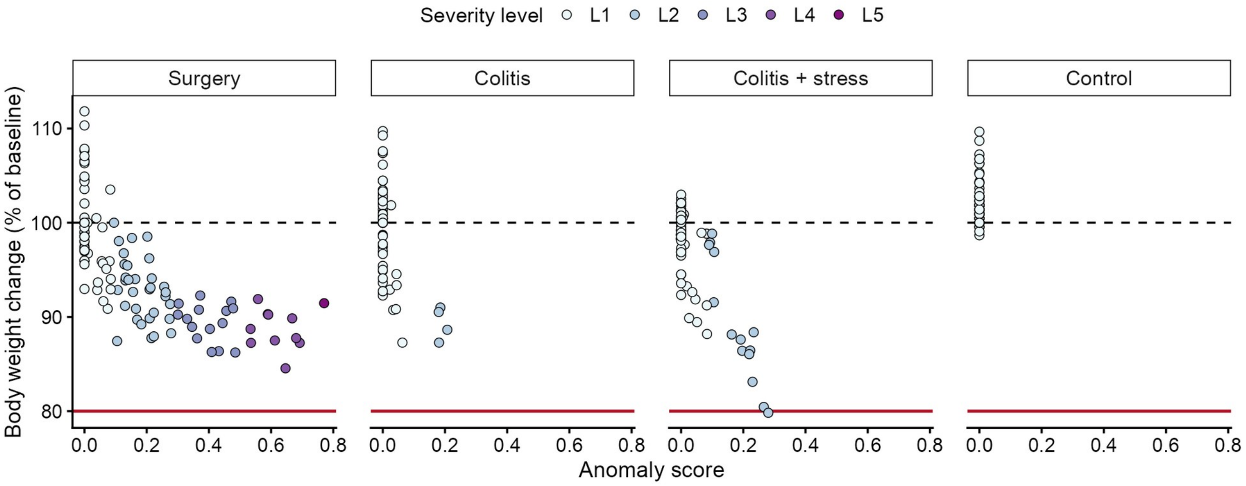


**Supplementary Figure S4.** Body weight change versus anomaly score. Dashed line, baseline body weight. Red line, humane endpoint of 20% weight loss.

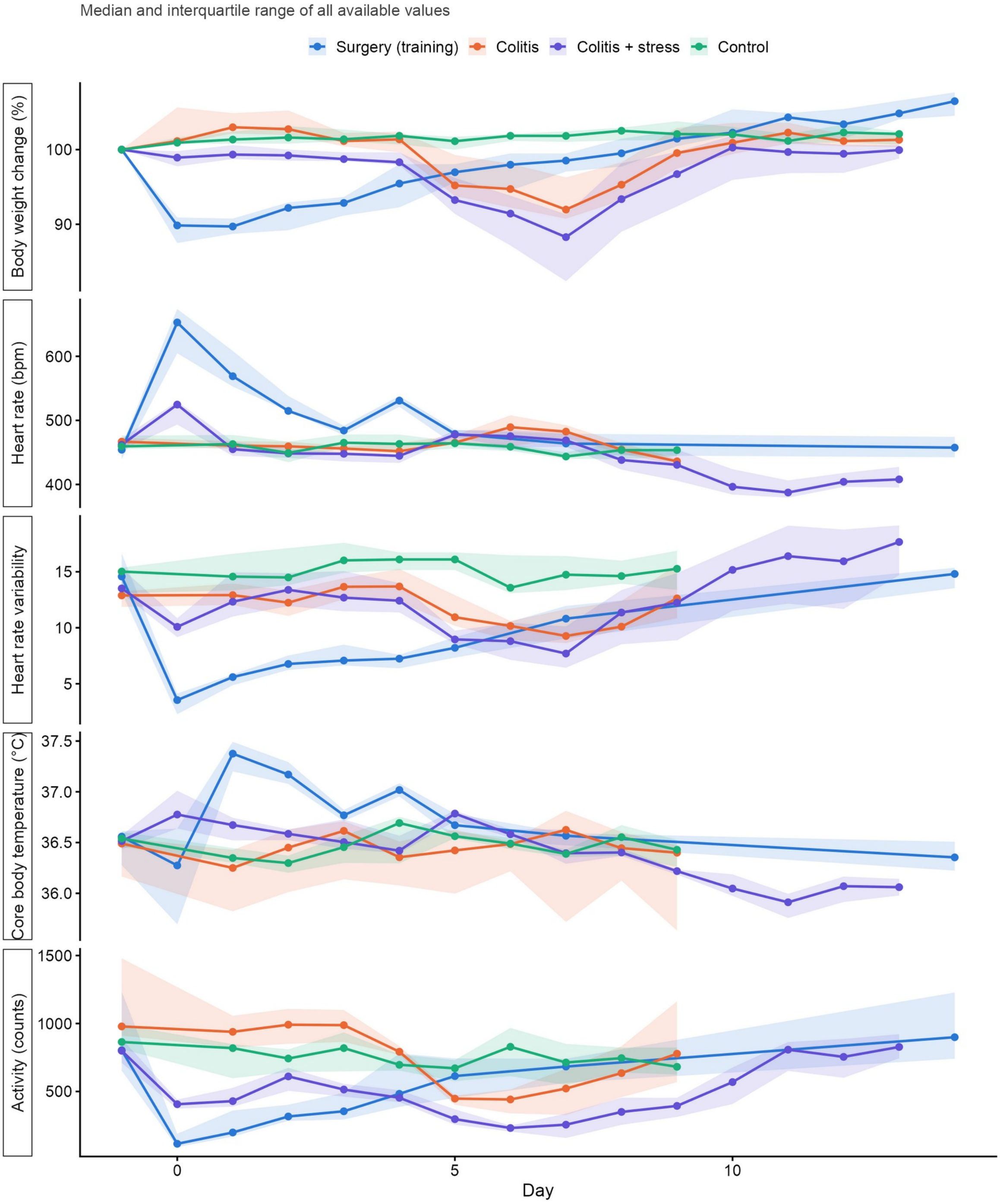



**Supplementary Figure S5.** Raw variables over time. Lines show the median, and ribbons show the interquartile range of all available values per group and day. HRV in ms.

### Supplementary Tables

**Supplementary Table S1.** Descriptive statistics per group and day for all complete observations. BWC, body weight change (body weight in % of the baseline weight). HR, heart rate. HRV, heart rate variability. Temp, core body temperature. Act, activity. Score, anomaly score (surgery mice scored out of sample). *n*, number of mice.

| | | Median [interquartile range] | | | | | |
|---|---|---|---|---|---|---|---|
| **Day** | ***n*** | **BWC (%)** | **HR (bpm)** | **HRV (ms)** | **Temp (°C)** | **Act (counts)** | **Score** |
| **Surgery (training)** | | | | | | | |
| -1 | 13 | 100.0 [100.0, 100.0] | 454 [440, 461] | 14.6 [13.1, 16.6] | 36.56 [36.28, 36.61] | 804 [653, 1234] | 0.00 [0.00, 0.00] |
| 0 | 13 | 89.8 [87.5, 90.9] | 653 [605, 674] | 3.5 [2.3, 4.1] | 36.27 [35.70, 36.64] | 115 [91, 189] | 0.59 [0.53, 0.67] |
| 1 | 13 | 89.7 [88.7, 90.8] | 569 [553, 608] | 5.6 [4.9, 5.8] | 37.38 [37.20, 37.49] | 198 [169, 360] | 0.37 [0.30, 0.44] |
| 2 | 13 | 92.2 [89.2, 92.9] | 515 [514, 538] | 6.8 [6.2, 7.5] | 37.17 [37.08, 37.29] | 316 [284, 402] | 0.21 [0.16, 0.26] |
| 3 | 13 | 92.9 [91.2, 93.7] | 484 [477, 492] | 7.1 [6.6, 8.5] | 36.77 [36.71, 36.82] | 354 [294, 491] | 0.08 [0.06, 0.13] |
| 4 | 13 | 95.5 [92.3, 98.0] | 531 [521, 538] | 7.2 [6.4, 7.6] | 37.02 [36.95, 37.08] | 483 [387, 780] | 0.15 [0.11, 0.20] |
| 5 | 13 | 97.0 [95.6, 98.0] | 479 [462, 485] | 8.2 [7.3, 9.2] | 36.67 [36.54, 36.78] | 613 [453, 743] | 0.00 [0.00, 0.01] |
| 7 | 13 | 98.5 [97.1, 99.5] | 464 [446, 479] | 10.8 [9.0, 11.9] | 36.57 [36.47, 36.59] | 683 [563, 741] | 0.00 [0.00, 0.00] |
| 14 | 13 | 106.5 [104.5, 107.7] | 458 [443, 474] | 14.8 [13.5, 15.4] | 36.35 [36.22, 36.51] | 899 [741, 1228] | 0.00 [0.00, 0.00] |
| **Colitis** | | | | | | | |
| -1 | 8 | 100.0 [100.0, 100.0] | 467 [462, 473] | 12.9 [11.9, 13.3] | 36.49 [36.16, 36.55] | 978 [912, 1479] | 0.00 [0.00, 0.00] |
| 1 | 8 | 103.0 [102.2, 104.9] | 461 [456, 468] | 12.9 [12.0, 13.9] | 36.25 [35.82, 36.43] | 939 [823, 1057] | 0.00 [0.00, 0.00] |
| 2 | 8 | 102.7 [102.0, 105.2] | 459 [450, 467] | 12.2 [11.1, 13.3] | 36.45 [36.01, 36.63] | 991 [851, 1107] | 0.00 [0.00, 0.00] |
| 3 | 8 | 101.1 [100.4, 102.2] | 456 [447, 460] | 13.7 [12.6, 14.4] | 36.62 [36.14, 36.71] | 988 [864, 1099] | 0.00 [0.00, 0.00] |
| 4 | 8 | 101.4 [99.6, 102.4] | 452 [448, 465] | 13.7 [12.3, 15.3] | 36.35 [36.08, 36.51] | 792 [769, 834] | 0.00 [0.00, 0.00] |
| 5 | 8 | 95.2 [93.8, 99.3] | 465 [464, 476] | 10.9 [10.2, 12.9] | 36.42 [36.00, 36.62] | 448 [402, 470] | 0.00 [0.00, 0.01] |
| 6 | 8 | 94.7 [92.2, 98.1] | 489 [459, 508] | 10.2 [8.9, 10.6] | 36.48 [36.22, 36.51] | 441 [339, 514] | 0.00 [0.00, 0.08] |
| 7 | 6 | 91.5 [90.6, 98.5] | 482 [472, 493] | 9.3 [8.6, 11.7] | 36.62 [35.72, 36.81] | 522 [328, 666] | 0.03 [0.01, 0.15] |
| 8 | 8 | 95.3 [93.2, 98.3] | 455 [448, 465] | 10.1 [9.9, 12.4] | 36.44 [36.12, 36.60] | 635 [458, 833] | 0.00 [0.00, 0.01] |
| 9 | 8 | 99.5 [97.5, 102.9] | 436 [431, 440] | 12.6 [10.9, 15.6] | 36.40 [35.63, 36.47] | 778 [569, 1163] | 0.00 [0.00, 0.00] |
| **Colitis + stress** | | | | | | | |
| -1 | 7 | 100.0 [100.0, 100.0] | 462 [454, 472] | 13.5 [13.1, 15.3] | 36.51 [36.43, 36.57] | 799 [710, 888] | 0.00 [0.00, 0.00] |
| 0 | 7 | 98.9 [97.8, 99.8] | 525 [493, 530] | 10.1 [9.2, 10.9] | 36.78 [36.64, 37.01] | 406 [374, 440] | 0.07 [0.00, 0.09] |
| 1 | 7 | 99.3 [98.7, 100.6] | 455 [445, 467] | 12.3 [11.0, 15.0] | 36.67 [36.52, 36.74] | 429 [388, 527] | 0.00 [0.00, 0.00] |
| 2 | 7 | 99.2 [98.5, 100.0] | 448 [442, 456] | 13.4 [11.9, 14.9] | 36.59 [36.52, 36.63] | 611 [505, 673] | 0.00 [0.00, 0.00] |
| 3 | 7 | 98.7 [98.5, 99.6] | 448 [436, 450] | 12.7 [11.5, 15.1] | 36.50 [36.44, 36.73] | 514 [462, 556] | 0.00 [0.00, 0.00] |
| 4 | 7 | 98.3 [97.9, 99.6] | 445 [434, 447] | 12.4 [11.4, 14.0] | 36.42 [36.39, 36.57] | 454 [422, 509] | 0.00 [0.00, 0.00] |
| 5 | 7 | 93.2 [91.4, 96.2] | 478 [474, 484] | 9.0 [8.6, 9.7] | 36.79 [36.71, 36.81] | 297 [256, 369] | 0.08 [0.01, 0.10] |
| 6 | 3 | 86.4 [84.8, 87.9] | 484 [475, 488] | 7.7 [7.3, 8.8] | 36.58 [36.55, 36.63] | 226 [185, 255] | 0.20 [0.12, 0.21] |
| 7 | 6 | 88.3 [82.4, 91.3] | 469 [459, 481] | 7.7 [6.4, 10.1] | 36.40 [36.29, 36.63] | 256 [158, 337] | 0.16 [0.02, 0.26] |
| 8 | 4 | 93.4 [89.0, 98.2] | 438 [423, 455] | 11.4 [8.5, 13.4] | 36.40 [36.37, 36.44] | 350 [255, 454] | 0.01 [0.00, 0.08] |
| 9 | 4 | 96.7 [92.4, 99.7] | 431 [406, 454] | 12.2 [8.9, 14.9] | 36.22 [36.19, 36.23] | 394 [313, 454] | 0.00 [0.00, 0.05] |
| 10 | 4 | 100.3 [95.9, 101.9] | 396 [384, 424] | 15.2 [11.5, 17.0] | 36.05 [35.98, 36.19] | 569 [408, 676] | 0.00 [0.00, 0.05] |
| 11 | 4 | 99.7 [96.9, 101.2] | 387 [379, 406] | 16.4 [12.2, 19.1] | 35.91 [35.76, 35.99] | 807 [651, 864] | 0.00 [0.00, 0.01] |
| 12 | 4 | 99.4 [96.9, 100.6] | 404 [396, 418] | 15.9 [11.7, 18.8] | 36.07 [35.91, 36.16] | 754 [601, 886] | 0.00 [0.00, 0.01] |
| 13 | 4 | 99.9 [98.8, 100.6] | 408 [395, 427] | 17.7 [14.7, 19.1] | 36.06 [35.98, 36.14] | 827 [744, 921] | 0.00 [0.00, 0.00] |

| | | **Median [interquartile range]** | | | | | |
|---|---|---|---|---|---|---|---|
| **Day** | ***n*** | **BWC (%)** | **HR (bpm)** | **HRV (ms)** | **Temp (°C)** | **Act (counts)** | **Score** |
| **Control** | | | | | | | |
| -1 | 8 | 100.0 [100.0, 100.0] | 459 [455, 476] | 15.0 [13.1, 15.4] | 36.54 [36.46, 36.61] | 864 [812, 991] | 0.00 [0.00, 0.00] |
| 1 | 8 | 101.4 [100.8, 102.4] | 463 [457, 477] | 14.6 [13.3, 16.6] | 36.35 [36.30, 36.45] | 819 [598, 848] | 0.00 [0.00, 0.00] |
| 2 | 8 | 101.6 [100.8, 103.1] | 449 [435, 467] | 14.5 [13.8, 17.1] | 36.30 [36.20, 36.37] | 742 [642, 809] | 0.00 [0.00, 0.00] |
| 3 | 8 | 101.4 [101.1, 102.7] | 465 [458, 478] | 16.0 [14.9, 17.6] | 36.45 [36.30, 36.57] | 819 [648, 934] | 0.00 [0.00, 0.00] |
| 4 | 8 | 101.9 [100.7, 102.1] | 463 [451, 478] | 16.1 [15.2, 16.7] | 36.69 [36.30, 36.75] | 696 [654, 772] | 0.00 [0.00, 0.00] |
| 5 | 8 | 101.1 [100.0, 101.7] | 464 [456, 467] | 16.1 [15.2, 16.7] | 36.56 [36.54, 36.61] | 671 [576, 731] | 0.00 [0.00, 0.00] |
| 6 | 8 | 101.9 [101.2, 102.1] | 459 [452, 463] | 13.6 [13.1, 16.5] | 36.49 [36.43, 36.55] | 828 [613, 967] | 0.00 [0.00, 0.00] |
| 7 | 6 | 102.1 [101.5, 102.7] | 444 [440, 450] | 14.7 [13.4, 16.4] | 36.39 [36.36, 36.43] | 713 [548, 850] | 0.00 [0.00, 0.00] |
| 8 | 8 | 102.5 [101.3, 102.9] | 454 [440, 467] | 14.6 [13.9, 16.0] | 36.55 [36.37, 36.67] | 745 [640, 823] | 0.00 [0.00, 0.00] |
| 9 | 8 | 102.1 [101.2, 103.8] | 454 [444, 464] | 15.3 [13.4, 16.9] | 36.43 [36.26, 36.53] | 681 [624, 823] | 0.00 [0.00, 0.00] |

**Supplementary Table S2.** Check of the heuristically chosen network settings by leave-one-animal-out cross-validation in the surgery mice (13 folds, 3 seeds, 5,100 epochs). One setting was varied at a time, and the two latent units were kept. Training and validation error, mean squared reconstruction error in the scaled variables, multiplied by 1,000. The validation error refers to the held-out mouse (mean and standard error over the 13 mice). Difference, setting minus main analysis, paired by mouse (mean and standard error). Ratio, validation error relative to the main analysis. This check was added after the analysis plan had been fixed and did not change the settings.

| Setting | Trainable parameters | Training error | Validation error (SE) | Difference (SE) | Ratio |
|---|---|---|---|---|---|
| **Main analysis: 5 hidden units, learning rate 0.001** | 87 | 4.84 | 6.62 (1.17) | ref. | 1.00 |
| 3 hidden units | 55 | 6.86 | 8.84 (1.50) | 2.22 (0.58) | 1.34 |
| 8 hidden units | 135 | 4.42 | 6.58 (1.31) | -0.04 (0.30) | 0.99 |
| 16 hidden units | 263 | 3.89 | 6.33 (1.26) | -0.30 (0.32) | 0.96 |
| Learning rate 0.0001 | 87 | 8.82 | 9.66 (1.19) | 3.03 (0.51) | 1.46 |
| Learning rate 0.01 | 87 | 3.34 | 6.67 (1.66) | 0.05 (0.82) | 1.01 |

ref., reference setting.

**Supplementary Table S3.** Severity levels. **(A)** Thresholds from optimal one-dimensional k-means ($k = 4$) on the in-sample training scores and number of observations per level and group after baseline (surgery mice scored out of sample). **(B)** Thresholds for $k = 3$ to 6 and share of the variance of the training scores explained by the clusters (86.4% for $k = 2$). The Bayesian information criterion favored $k = 6$.

##### (A) Levels of the main analysis

| | | Observations after baseline | | | |
| --- | --- | --- | --- | --- | --- |
| **Level** | **Range of the score** | **Surgery** | **Colitis** | **Colitis + stress** | **Control** |
| L1 | 0.00 to 0.09 | 47 | 66 | 61 | 70 |
| L2 | 0.09 to 0.29 | 31 | 4 | 14 | 0 |
| L3 | 0.29 to 0.53 | 15 | 0 | 0 | 0 |
| L4 | 0.53 to 0.73 | 10 | 0 | 0 | 0 |
| L5 | above 0.73 | 1 | 0 | 0 | 0 |

##### (B) Other numbers of clusters

| | | | Observations above L1 | | | Highest level | |
| --- | --- | --- | --- | --- | --- | --- | --- |
| **k** | **Thresholds** | **Variance explained** | **Colitis** | **Colitis + stress** | **Control** | **Colitis** | **Colitis + stress** |
| 3 | 0.14, 0.42 | 93.6% | 4 | 9 | 0 | L2 | L2 |
| **4** | **0.09, 0.29, 0.53** | **96.9%** | **4** | **14** | **0** | **L2** | **L2** |
| 5 | 0.09, 0.28, 0.49, 0.64 | 97.9% | 4 | 14 | 0 | L2 | L2 |
| 6 | 0.04, 0.15, 0.31, 0.49, 0.64 | 98.8% | 5 | 20 | 0 | L3 | L3 |

Bold, the number of clusters used in the main analysis.

**Supplementary Table S4.** All endpoints for the autoencoder ensemble, PCA, the Mahalanobis distance in the input space, and RELSA. **(A)** Spearman correlation with RELSA (day -1 excluded, 95% animal-bootstrap CI) and difference to the autoencoder (comparator minus autoencoder, 95% paired bootstrap CI). Surgery mice were scored out of sample. Observations: complete observations after baseline with a RELSA value. All control autoencoder scores were 0, so no correlation could be computed. **(B)** AUC of the largest value per mouse on days 1 to 9 (95% bootstrap CI, two-sided exact permutation p-value) and difference to the autoencoder.

##### (A) Agreement with RELSA

| Score | Group | $\rho$ with RELSA [95% CI] | Difference [95% CI] | Observations | Mice |
| --- | --- | --- | --- | --- | --- |
| Autoencoder | Surgery (training) | 0.91 [0.87, 0.96] | ref. | 103 | 13 |
| | Colitis | 0.63 [0.42, 0.76] | ref. | 68 | 8 |
| | Colitis + stress | 0.70 [0.46, 0.81] | ref. | 75 | 7 |
| | Control | n.a. | n.a. | 65 | 8 |
| PCA | Surgery (training) | 0.91 [0.86, 0.95] | -0.01 [-0.03, 0.01] | 103 | 13 |
| | Colitis | 0.36 [0.08, 0.67] | -0.28 [-0.50, 0.04] | 68 | 8 |
| | Colitis + stress | 0.77 [0.65, 0.84] | 0.07 [-0.01, 0.26] | 75 | 7 |
| | Control | -0.03 [-0.16, 0.15] | n.a. | 65 | 8 |
| Mahalanobis distance | Surgery (training) | 0.87 [0.80, 0.92] | -0.05 [-0.10, -0.002] | 103 | 13 |
| | Colitis | 0.62 [0.39, 0.79] | -0.01 [-0.16, 0.17] | 68 | 8 |
| | Colitis + stress | 0.68 [0.45, 0.84] | -0.02 [-0.08, 0.09] | 75 | 7 |
| | Control | 0.22 [-0.14, 0.55] | n.a. | 65 | 8 |

ref., reference. n.a., not available. CI, confidence interval.

##### (B) Separation from control mice

| Score | Comparison | AUC [95% CI] | $p$ | Difference [95% CI] |
| --- | --- | --- | --- | --- |
| Autoencoder | Colitis versus control | 0.88 [0.75, 1.00] | 0.007 | ref. |
| | Colitis + stress versus control | 0.86 [0.71, 1.00] | 0.007 | ref. |
| PCA | Colitis versus control | 0.77 [0.53, 1.00] | 0.054 | -0.11 [-0.28, 0.00] |
| | Colitis + stress versus control | 0.91 [0.71, 1.00] | 0.004 | 0.05 [-0.05, 0.21] |
| Mahalanobis distance | Colitis versus control | 0.81 [0.55, 1.00] | 0.038 | -0.06 [-0.28, 0.09] |
| | Colitis + stress versus control | 0.93 [0.75, 1.00] | 0.004 | 0.07 [-0.04, 0.21] |
| RELSA | Colitis versus control | 0.93 [0.77, 1.00] | 0.002 | 0.05 [-0.05, 0.19] |
| | Colitis + stress versus control | 0.98 [0.89, 1.00] | $< 0.001$ | 0.12 [0.00, 0.29] |

ref., reference. CI, confidence interval. AUC, area under the receiver operating characteristic curve.

**Supplementary Table S5.** Model reporting adapted from the DOME recommendations,[1] which were written for supervised learning. The data are those of the RELSA study.[2]

| Item | This study |
| --- | --- |
| **Data** | |
| Provenance | Public raw data of the RELSA study, github.com/mytalbot/RELSA, folder raw_data, commit e68e845 |
| Splits | Training: 13 surgery mice, days -1, 0, 1, 3, 7, 14 (78 observations). Test: colitis (8 mice), colitis + stress (7 mice), control (8 mice), all complete observations from day -1 to day 13 |
| Redundancy between splits | The 7 colitis + stress mice are 7 of the 13 training mice, studied after 28 days of recovery. Sensitivity analysis with 31 networks trained on the 6 other mice: $\rho$ with RELSA in the colitis + stress group 0.68 versus 0.70, AUC 0.93 versus 0.86 for colitis + stress and 0.81 versus 0.88 for colitis, 0 control observations outside the baseline region |
| Availability | Raw data public. Derived data available from the corresponding author on request |
| **Optimization** | |
| Algorithm | Dense autoencoder 5-5-2-5-5, tanh, linear output, Adam (learning rate 0.001), mean squared error, mini-batch 32, Glorot uniform initial weights, zero initial biases |
| Data encoding | Min-max scaling with parameters of the training data, applied unchanged to test data |
| Parameters | 87 trainable parameters per network. Settings chosen heuristically and checked by leave-one-animal-out cross-validation in the training mice: 5,100 epochs on the plateau of the validation loss (Supplementary Figure S1), hidden-layer width and learning rate in Supplementary Table S2 |
| Features | BWC, HR, HRV, Temp, Act. No feature selection |
| Regularization | None apart from the number of epochs. Ensemble of 31 networks (seeds 1 and 101 to 130) |
| Configuration | Analysis plan and all settings available from the corresponding author on request |
| **Model** | |
| Interpretability | Two-dimensional latent space shown for one network. The score is a distance in this space |
| Output | Continuous anomaly score (median over 31 networks). Levels L1 to L5 from fixed training thresholds |
| Execution time | 465 networks (31 full, 403 leave-one-animal-out, 31 animal-disjoint) in about 25 min on 12 CPU threads |
| Availability | Network outputs, latent space and weights of one network, scaling parameters and thresholds available from the corresponding author on request |
| **Evaluation** | |
| Method | Leave-one-animal-out scoring of the training mice. Application to three test groups. Agreement with RELSA, a composite of the same inputs. Known-groups comparison (colitis versus control) |
| Performance measures | Spearman correlation with animal-level bootstrap CI, AUC with exact permutation test, share of control observations outside the baseline region |
| Comparison | PCA with the same ellipse construction, Mahalanobis distance in the input space, RELSA |
| Confidence | Animal-level bootstrap CIs for correlations, AUCs and paired differences. Single networks versus ensemble. Animal overlap, scaling and level thresholds as sensitivity analyses |
| Availability | All results as CSV files, available from the corresponding author on request |

### References


1. Walsh I, Fishman D, Garcia-Gasulla D, et al. DOME: Recommendations for supervised machine learning validation in biology. *Nat Methods* 2021; 18: 1122–1127.
2. Talbot SR, Struve B, Wassermann L, et al. RELSA—A multidimensional procedure for the comparative assessment of well-being and the quantitative determination of severity in experimental procedures. *Front Vet Sci* 2022; 9: 937711.
